# A Dual Stress Strategy for Stabilizing Microalgae–Bacteria Consortia in Onsite Wastewater Treatment

**DOI:** 10.64898/2026.12.22.776269

**Authors:** Pourya Alipouratmianlu, Rishabh Shukla, Zhiyue Wang

## Abstract

Mechanistic modeling can support the design of microbial consortia for decentralized onsite wastewater treatment, where aeration energy requirements constrain nitrogen removal efficiency and stability. To address this challenge, we developed a mechanistic algal-bacterial sequencing batch reactor model to evaluate diurnal operation with source separation. Dual stressor alternation with targeted control of free ammonia (FA) and free nitrous acid (FNA) was investigated to suppress nitrite-oxidizing bacteria (NOB) while maintaining a stable consortium of microalgae and ammonia-oxidizing bacteria (AOB) for shortcut nitrogen removal. Using a selected dual-stressor target window (FA = 0.8–21 mg NH₃-N L⁻¹ and FNA < 0.1 mg HNO₂-N L⁻¹), light-phase urine feeding provided ammonia that was selectively oxidized to nitrite, with negligible nitrate accumulation. Subsequent blackwater dosing facilitated efficient anoxic reduction. Over a 30-day simulation, microalgae, AOB, and heterotrophs stabilized 825, 231, and 799 mg COD L⁻¹ respectively, over cycles 21–30, while NOB declined to near zero. Simulation achieved 84% dissolved inorganic nitrogen (DIN) and 57% COD removal, averaged over cycles 21–30, with calculated nitrite selectivity near 100%. The framework links microbial growth and inhibition with temperature-dependent FA/FNA equilibria and combines Morris screening with functional principal component analysis to identify controls on consortium dynamics. Algal retention ranked highest for DIN removal, COD removal, and the algal-to-bacterial biomass ratio. Overall, this modeling approach provides a basis for screening operating conditions and prioritizing experiments for the design and optimization of microbial consortia.

## 1. Introduction

Onsite wastewater treatment systems (OWTS) are widely used in regions without centralized wastewater treatment infrastructure. However, the discharge from substandard systems poses significant environmental and public health challenges, particularly in coastal areas and zones with shallow groundwater (Mezzacapo et al., 2020). Aeration, an essential process in wastewater treatment, facilitates microbial processes by supplying oxygen, enhancing nitrogen removal, and reducing contaminants. Despite its effectiveness, aeration accounts for 65–70% of the energy consumption in centralized wastewater treatment plants (WWTPs), creating economic and environmental burdens (Jamaludin et al., 2024). In centralized activated-sludge plants, the overall energy consumption typically ranges from 0.3 to 0.8 kWh m⁻³ of wastewater treated, depending on plant size and treatment requirements (Gude, 2015; Tchobanoglous et al., 2014). Gravity-driven OWTS systems such as septic tanks and constructed wetlands may consume less than 0.05 kWh m⁻³, whereas aerated package systems can require higher energy inputs, ranging from 0.1–0.4 kWh m⁻³, depending on aeration intensity (Luostarinen & Rintala, 2005; Massoud et al., 2009). To further reduce aeration energy demand in these systems, researchers have explored the integration of microalgae into OWTS, where oxygen produced through photosynthesis can support microbial treatment processes and partially replace mechanical aeration. High-rate algal pond (HRAP) systems, for example, consume as little as 0.06–0.25 kWh/m³, compared to activated sludge systems, which typically require 0.38–1.26 kWh/m³. This reduction in aeration demand enables a more efficient and sustainable nitrogen removal process when combined with nitrifying bacteria (Mohsenpour et al., 2021). In addition, when combined with by-product recovery strategies such as biofertilizer and biogas production, algal processes can further enhance their cost-effectiveness and environmental sustainability (Santos et al., 2022).

Cultivation of a stable nitrifying microbial community favors ammonia-oxidizing bacteria (AOB) over nitrite-oxidizing bacteria (NOB), which enables shortcut nitrogen removal and savings in operational cost. Reduction of about 40–100% carbon demand, 25–60% of oxygen demand, and 33–80% of sludge production can be achieved (Scherson & Criddle, 2014). Strategies such as controlling dissolved oxygen (DO), adjusting pH, and leveraging environmental conditions like temperature and light have been employed to suppress NOB growth while promoting AOB activity (Roothans et al., 2025). Algae can enhance this process by supplying oxygen and supporting AOB activity. However, other aspects of algae-bacteria interactions, such as the competition between heterotrophs and autotrophs for oxygen in the presence of organic carbon sources, can significantly impact system performance. Heterotrophic bacteria may outcompete nitrifiers for oxygen, thereby reducing the efficiency of autotrophic processes like partial nitrification and anammox (Fuentes et al., 2016; Wyatt et al., 2019). Maintaining a stable consortium of AOB and microalgae remains challenging, particularly in environments with high concentrations of free ammonia (FA) and free nitrous acid (FNA), which can inhibit microbial processes (Yu et al., 2025).

FA and FNA influence the dynamics of AOB–algae consortia, both as essential components of the nitrogen cycle and as potential inhibitors. FA provides the nitrogen source for AOB, but excessive levels (typically above ∼10–150 mg NH₃–N L⁻¹ for AOB inhibition and ∼0.1–1.0 mg NH₃–N L⁻¹ for NOB inhibition) can disrupt microbial stability (Liu et al., 2023; Vadivelu et al., 2007). FNA, derived from nitrite, has a dual role as an antimicrobial agent and a promoter of microbial aggregation through the production of extracellular polymeric substances (EPS) (Jiang et al., 2023). These properties make FNA particularly valuable in partial nitrification systems that aim to accumulate nitrite while suppressing NOB. By alternating FA and FNA exposure, partial nitrification processes have achieved high nitrite accumulation rates, enhancing nitrogen removal efficiency (Bu et al., 2025; Yao et al., 2021). Additionally, FNA-stimulated systems have demonstrated improved biomass retention, reduced sludge production, and increased lipid and pigment synthesis in algae (Alishah Aratboni et al., 2019), furthering the potential for bioenergy and bioproduct recovery (Sarma et al., 2021).

Recent advances in mechanistic and numerical modeling have improved understanding of wastewater treatment processes and water quality dynamics (Alipour Atmianlu et al., 2025; Badp & Lwiza, 2025; Bella et al., 2026). For example, RWQM1 (Solimeno et al., 2015), ASM-A (Wágner et al., 2016), extensions of Activated Sludge Models (ASM1, ASM2d, ASM3) (Henze et al., 2015), the ALBA model (Casagli et al., 2021), and HRAP-based models (Solimeno et al., 2017) have improved the representation of microalgae–bacteria interactions by incorporating processes such as photosynthesis, nutrient uptake, oxygen transfer, and environmental dependencies. However, these models still lack key inhibitory factors such as FA and FNA.

We propose alternating FA and FNA exposure as dual stressors to stabilize microalgae–bacteria consortia for OWTS. We evaluate this via a mechanistic modeling framework integrating FA and FNA inhibition to assess feasibility and optimize operational conditions, providing insights for stable, efficient nutrient removal.

## 2. Materials and methods

### 2.1. Model objectives and scope

A mechanistic model was developed to describe microalgae–bacteria interactions in a sequencing batch reactor (SBR) operated under alternating light and dark conditions. The model integrates biological, chemical, and physical processes that control nitrogen and carbon cycling, microbial dynamics, and gas transfer. Particular emphasis was placed on quantifying inhibition by FA and FNA on AOB, NOB, and microalgae.

The model consists of 19 state variables (Table S₁). Soluble nitrogen species include ammonium (*S*_NH4_, mg N L⁻¹), free ammonia (*S*_NH3_, mg N L⁻¹), nitrite (*S*_NO2_, mg N L⁻¹), and nitrate (*S*_NO3_, mg N L⁻¹). Inorganic carbon species include dissolved carbon dioxide (*S*_CO2_, mg C L⁻¹), bicarbonate (*S*_HCO3_, mg C L⁻¹), and carbonate (*S*_CO3_, mg C L⁻¹). Other soluble components include phosphate (*S*_PO4_, mg P L⁻¹), dissolved oxygen (*S*_O2_, mg O₂ L⁻¹), readily biodegradable substrate (*S*_S_, mg COD L⁻¹), soluble inert organics (*S*_I_, mg COD L⁻¹), proton concentration (*S*_H_, mol L⁻¹), and hydroxide concentration (*S*_OH_, mol L⁻¹). Particulate components include microalgal biomass (*X*_ALG_), ammonia-oxidizing bacteria (*X*_AOB_), nitrite-oxidizing bacteria (*X*_NOB_), heterotrophic biomass (*X*_H_), slowly biodegradable particulate substrate (*X*_S_), and inert particulate organic matter (*X*_I_), all expressed as mg COD L⁻¹.

The temporal evolution of all state variables was described using a Gujer matrix-based mass balance formulation: dS/dt = Vᵀρ + Δ, where S represents the state variable vector, ρ is the process rate vector, and V is the stoichiometric matrix, and Δ redistributes inorganic carbon and TAN uptake among the dissolved species in the rate expressions. The transpose (T) aligns coefficients with state variables during multiplication, allowing the rate of change to equal the sum of all process contributions. Proton fluxes, including the contribution from water dissociation, are expressed in mol L⁻¹ d⁻¹. Carbon, nitrogen, phosphorus and ionic charge balances are represented by stoichiometric coefficients based on the model yields and elemental compositions (Casagli et al., 2021; Gujer et al., 1999; U.S. Environmental Protection Agency, 2010). Anoxic nitrate respiration depends on nitrate availability; anoxic nitrite reduction does not consume molecular oxygen (Tables S6–S7).

The model accounts for 25 distinct processes, including the growth, respiration, and decay of AOB, NOB, heterotrophs, and microalgae. It also incorporates acid–base equilibria for the CO_2_–HCO_3_^-^–CO_3_^2-^ and NH_4_^+^–NH_3_ systems, NH_3_ stripping, and gas–liquid transfer of O_2_ and CO_2_.

Total ammonia nitrogen (TAN) was defined as the sum of ammonium and free ammonia concentrations (Wang et al., 2020):

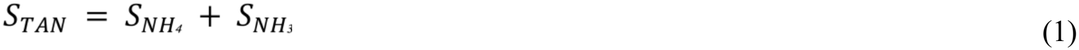

Free ammonia concentration (FA, mg L⁻¹ as NH₃) was calculated dynamically as a function of TAN, pH, and temperature according to the equilibrium dissociation of ammonium (Moerland et al., 2021):

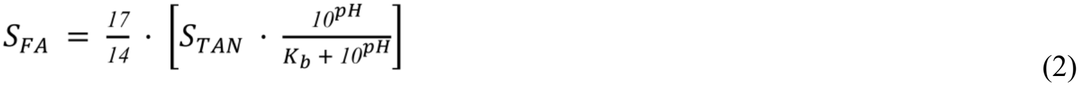

where K_b_ is the temperature-dependent ammonium dissociation constant.

Free nitrous acid concentration (FNA, mg L⁻¹ as HNO₂) was calculated from nitrite concentration, pH, and temperature using the corresponding equilibrium relationship (Miao et al., 2018):

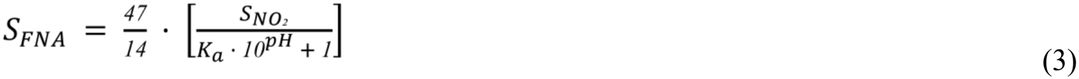

where K_a_ is the temperature-dependent nitrous acid dissociation constant.

### 2.2. Inhibition kinetics

The implemented model represents FA inhibition of AOB using a non-competitive function:

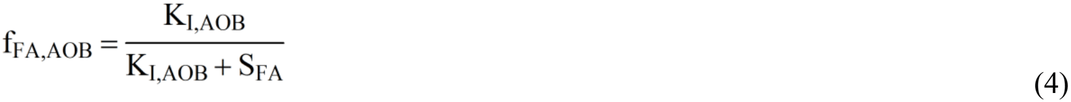

In addition, non-competitive inhibition by free nitrous acid is included (Jiménez et al., 2012):

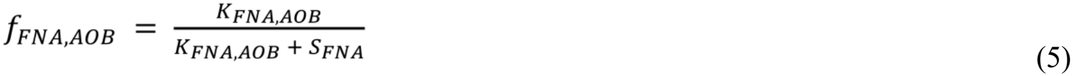

NOB are inhibited non-competitively by both FA and FNA (Duan et al., 2019):

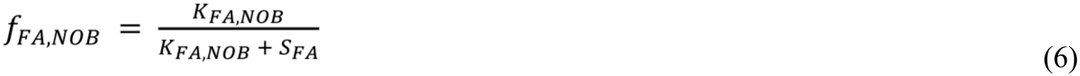

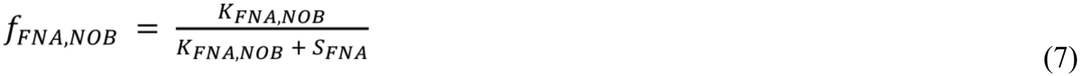

In addition, substrate inhibition on nitrite is represented using a Haldane-type function. Microalgal growth is inhibited non-competitively by both FA and FNA (Abbew et al., 2022; E.-J. Kim et al., 2022):

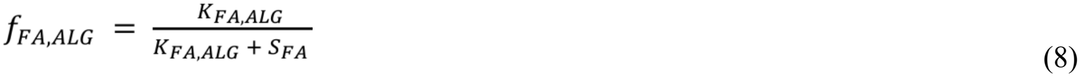

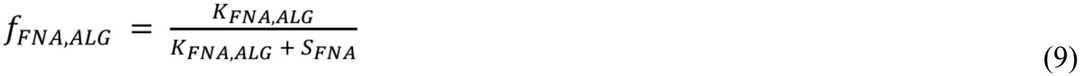

### 2.3. Light limitation

Microalgal growth is regulated by light availability using a Monod-type saturation function (Montoya-Vallejo et al., 2023):

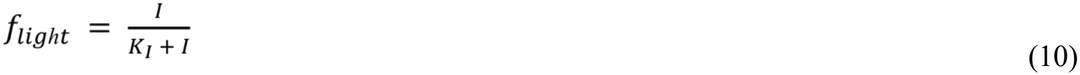

where I is the effective light intensity after self-shading (*I* = *I_day_*exp[-0.0002 *X_ALG_*], with *X_ALG_* in mg COD L⁻¹) and *K_I_* is the half-saturation constant for light. A 12 h light and 12 h dark cycle was imposed. During the dark phase, light intensity was set to zero, thereby suppressing photosynthetic growth while respiration and decay processes continued.

### 2.4. Gas–liquid mass transfer

Gas–liquid transfer of oxygen and carbon dioxide is modelled with a linear driving-force expression based on the difference between the saturation and bulk liquid concentrations (Puig-I-Laborda et al., 2026; Villadsen et al., 2011):

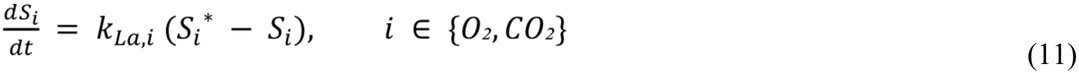

where *S_i_* (g m⁻³) is the bulk liquid concentration of gas *i*, *k_La,i_* (h⁻¹) is its overall volumetric mass transfer coefficient, and *S_i_\** is its saturation concentration in equilibrium with the gas phase, obtained from Henry’s law as a function of temperature (and salinity for O₂). The CO₂ coefficient was scaled from that of oxygen by the diffusivity ratio:

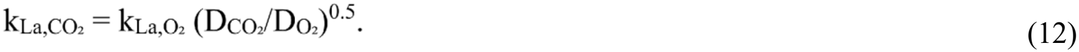

Free ammonia (FA) stripping to the gas phase is represented as a first-order removal process proportional to the free ammonia concentration in the liquid phase (E. J. Kim et al., 2021):

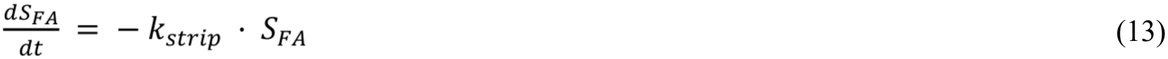

where *k_strip_*(h⁻¹) is the first-order stripping rate coefficient, which depends on the air–liquid mass transfer coefficient, the Henry’s law constant for NH₃, and the system aeration rate.

### 2.5. Numerical simulation

The model equations were solved using the LSODA numerical integration algorithm. Sequencing batch reactor operation was simulated through dynamic feeding, light–dark cycling, decanting, and solids wasting. The stoichiometric matrix accounts for carbon, nitrogen, phosphorus and ionic charge balances, with N₂ and gas exchange treated as open fluxes. COD removal was calculated from the effluent mass of soluble and particulate substrate and inert organic fractions, excluding living biomass. The relative tolerance was 10⁻⁹, absolute tolerance 10⁻⁸ (10⁻¹² for H⁺ and OH⁻), and maximum integration step 1/96 d for the baseline. The numerical output was recorded at 481 times per half-cycle.

### 2.6. Reactor configuration and operational characteristics

The modeled system represents a sequencing batch reactor (SBR) operated with a retained reactor volume of 482 L at the beginning of each cycle. The reactor was assumed to be completely mixed, with no spatial gradients in substrate or biomass concentrations. One diurnal SBR cycle of 24 h was simulated, consisting of a 12 h light phase followed by a 12 h dark phase. Temperature followed *T(t)* = 20 + 3 cos[2π(t − 0.375)] °C, with *t* in days, varying continuously between 17 and 23 °C through both light and dark phases. The temperature correction factors *f_TMBT_* = 1.5^[(*T(t)* − 20)/10] and *f_TFST_* = 2^[(T(t) − 20)/10], and the FA/FNA dissociation constants, were evaluated at the instantaneous temperature. No continuous hydraulic inflow or outflow occurred during the reaction phases; instead, feeding and decanting were implemented as discrete events. Urine feeding was applied at the start of the light phase (t = 0 d, 12 L), and blackwater feeding was applied at the light-to-dark transition (t = 0.5 d, 425 L), increasing the maximum working volume to 919 L. At the end of each cycle, 437 L was decanted to restore the retained reactor volume to 482 L for the next cycle.

### 2.7. Influent composition and feeding strategy

Two distinct influent streams were considered: source-separated urine and a highly diluted residual household stream after urine diversion, referred to here as blackwater. The urine feed was selected to represent stored, high-strength source-separated urine, consistent with reported stored/fermented urine compositions with TAN in the range of 5.2-8.1 g N L⁻¹, phosphorus around 0.5 g P L⁻¹, COD around 5-10 g COD L⁻¹, and carbonate/inorganic carbon around 2.5-3.2 g C L⁻¹ (Larsen et al., 2021; Maurer et al., 2006; Udert et al., 2006). The model urine feed therefore used TAN = 6000 mg N L⁻¹, dissolved phosphate = 500 mg P L⁻¹, total COD = 5333 mg COD L⁻¹, and total inorganic carbon = 2533 mg C L⁻¹.

The blackwater feed represented a highly diluted residual stream after urine diversion, consistent with the major contribution of urine to nitrogen in domestic wastewater and the expected reduction in residual-stream nitrogen after urine separation (Larsen et al., 2021; Wilsenach & Van Loosdrecht, 2006). The model blackwater feed used TAN = 11.54 mg N L⁻¹, dissolved phosphate = 3.08 mg P L⁻¹, total COD = 400 mg COD L⁻¹, and total inorganic carbon = 55.3 mg C L⁻¹. TAN was partitioned into NH₄⁺ and NH₃ using pH- and temperature-dependent ammonia equilibrium relationships (Eshetu Moges et al., 2018; Hernández Leal et al., 2011; Malila et al., 2019; Wang et al., 2023), and COD was divided into soluble/particulate and biodegradable/inert fractions following ASM-based wastewater characterization practice (Roeleveld & Van Loosdrecht, 2002).

The feeding strategy was designed to separate the nitrogen-rich and carbon-rich functions of the two influent streams within one diurnal SBR cycle. Urine was added at the beginning of the light phase to create a high-TAN, low-COD condition that promoted FA-driven ammonia oxidation and nitrite accumulation while maintaining selective pressure against NOB. Blackwater was added at the transition to the dark phase to provide biodegradable organic carbon under low-oxygen conditions, supporting heterotrophic nitrite reduction and helping reset the reactor for the next urine-fed light phase. Thus, the cycle intentionally coupled daytime nitritation with nighttime denitritation using source-separated feeding rather than external aeration or chemical dosing.

### 2.8. Global sensitivity analysis

Global sensitivity was evaluated for the 30-cycle baseline under the repeating 17–23 °C temperature cycle and a nominal solids retention time of 60 d. Fourteen inputs were screened using Morris trajectories, including four maximum growth rates, five inhibition constants, the oxygen transfer and ammonia stripping coefficients, the nitrite reduction yield, and the algal and nitrite-oxidizing bacterial retention fractions. Each input was varied from 80% to 120% of its nominal value. These bounds define the screening domain. Reactor volume, feed composition and schedule, and the remaining inputs were fixed. Thirty trajectories on a 20-level grid with a jump of 10 levels (random seed 20261105) yielded 450 parameter evaluations plus the nominal run. The temperature-dependent rate equations were integrated with LSODA, treating the light and dark phases as separate intervals. Temperature was calculated at each solver evaluation. The standard relative and absolute tolerances were 10⁻⁹ and 10⁻⁸, respectively (10⁻¹² for H⁺ and OH⁻), with a maximum step of 1/96 d. Five runs were evaluated with a relative tolerance of 10⁻¹⁰, absolute tolerances 100-fold smaller, and a maximum step of 1/192 d. The numerical output was recorded at 481 times per half-cycle.

The scalar responses were mean dissolved inorganic nitrogen (DIN) removal and COD removal in cycles 21–30, the maximum sampled free nitrous acid (FNA) concentration on a molecular HNO₂ mass basis over cycles 21–30, and the ratio of mean algal biomass to mean bacterial biomass over the same window. DIN comprised ammonium, ammonia, nitrite and nitrate. Morris screening was also applied to functional principal component scores for 11 time-dependent outputs. The cycle 1 and cycle 30 profiles were centered and decomposed separately at 25 evenly spaced times per half-cycle using trapezoid weights within each phase to preserve the discontinuity at the blackwater feed.

For each response, the elementary effect was the change in response divided by the signed change in the normalized input, multiplied by the ratio of the input and response standard deviations across the design. The mean absolute elementary effect (μ*) was used to rank inputs. The standard deviation of the effects (σ) describes variation across trajectories arising from nonlinearity, interactions, or both. Bootstrap intervals for μ* were computed from 1,000 trajectory resamples with fixed scaling and a fixed functional principal component basis.

## 3. Results and Discussion

### 3.1. Effects of FA & FNA inhibition on microalgae, AOB, and NOB

A FA-FNA heatmap was constructed to define a target operational window that maintains AOB and microalgal activity while suppressing NOB (Figure 1). The selected window was based on the overlapping region where AOB and microalgae retained favorable daily-mean specific growth rates, while NOB remained in a comparatively low-growth region. Along the FA axis, microalgae showed broad tolerance and maintained favorable growth, whereas AOB remained active under 21 mg NH_3_-N L^-1^. In contrast, growth of NOB declines strongly as FA increases beyond 0.8 mg NH_3_-N L^-1^. With increasing FNA concentrations, microalgae, AOB, and NOB are inhibited at varying sensitivities. The upper FNA limit is thus capped at 0.1 mg HNO_2_-N L^-1^ as a conservative selected subset. Rates were averaged over the continuous 17–23 °C temperature cycle and 12 h light–12 h dark schedule at a fixed post-urine reference state.

**Figure 1.**
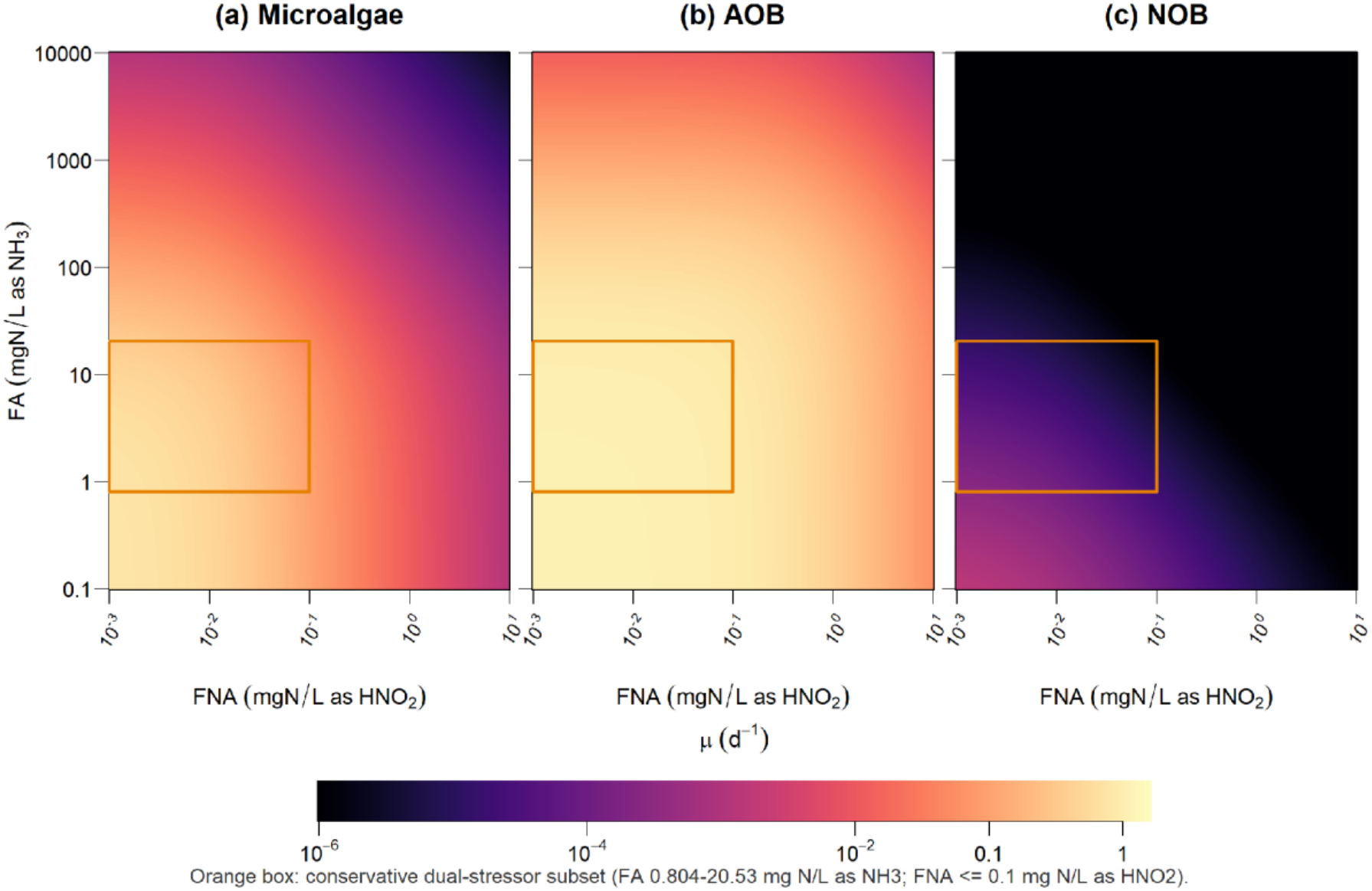
Influence of Free Ammonia (FA) and Free Nitrous Acid (FNA) on the Daily-Mean Specific Growth Rates of (a) Microalgae, (b) Ammonia-Oxidizing Bacteria (AOB), and (c) Nitrite-Oxidizing Bacteria (NOB).

To relate this window to practical reactor operation conditions, these limits were converted to equivalent TAN and nitrite concentrations. At pH 8, the target FA window of 0.8–21 mg NH3-N L-1 corresponds to a TAN range of about 17–671 mgN/L over 17–23 °C. For FNA, the maximum amount of nitrite at the end of nitritation corresponds to about 36–42 mgN/L at pH 6 over the same temperature range. This screening window identifies conditions favorable for TAN oxidation, nitrite accumulation, and selective NOB suppression.

### 3.2. Diurnal dual-stressor operation with source separation

Achieving dual-stressor operation within the selected FA-FNA window can be supported by combining source separation with the natural day-night cycle of onsite treatment. In this one-day operational cycle, N-rich urine loading during the light phase promotes FA/FNA-based nitritation and NOB suppression, while C-rich blackwater loading during the dark phase supplies organic carbon for denitritation and prepares the reactor for the next cycle.

During the day phase, urine addition created an N-rich condition that promoted TAN oxidation and nitrite accumulation. As shown in Figure 2a, TAN started at 200 mg N L⁻¹ after urine addition and was almost completely consumed by the end of the light phase, while NO₂⁻-N increased to 109 mg N L⁻¹ and NO₃⁻-N remained negligible (0.04 mg N L⁻¹). This indicates that ammonia oxidation mainly stopped at nitrite rather than proceeding to nitrate. The oxygen profile in Figure 2b shows the balance between oxygen consumption and algal oxygen production. DO was replenished by photosynthesis and reached 6.8 mg O₂ L⁻¹ at the end of the light phase. The pH profile in Figure 2d shows that pH ranged from 7.2 to 8.6 over the first cycle. This pH range allowed FA to reach an inhibitory peak of 23 mg NH₃-N L⁻¹ (28 mg NH₃ L⁻¹), while FNA increased with nitrite accumulation but remained below the selected upper limit, with a maximum of 0.016 mg HNO₂-N L⁻¹ (0.055 mg HNO₂ L⁻¹). FA briefly exceeded the selected screening window.

**Figure 2.**
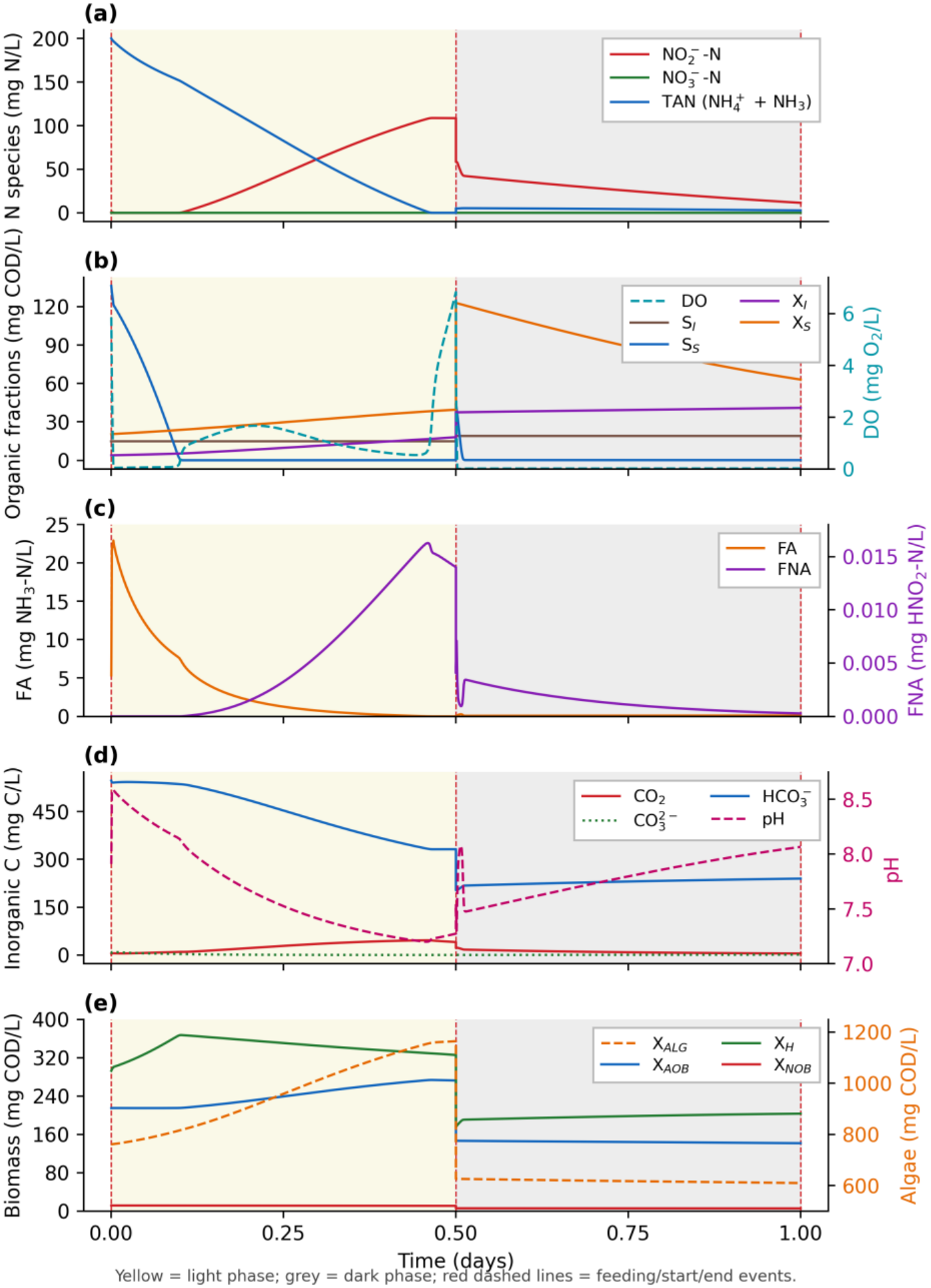
Changes of (a) nitrogen species, (b) organic carbon fractions and DO, (c) FA and FNA on a nitrogen mass basis, (d) inorganic carbon species and pH, and (e) biomass concentrations in a simulated 24-hour diurnal cycle. The transition from light to dark conditions occurs at t = 0.5 d.

During the night phase, blackwater addition shifted the reactor from a urine-driven nitritation phase to a carbon-supported anoxic phase. Under the low-oxygen night condition, NO₂⁻-N decreased from 58 to 11 mg N L⁻¹ with denitrification using organic carbon provided by blackwater. DO declined to 0.02 mg O₂ L⁻¹ and pH reached 8.1 at the end of the cycle.

Overall, the key operational parameters for this strategy include urine-driven TAN/FA peak, end-of-day NO₂⁻-N/FNA peak, pH range, DO availability, alkalinity buffering, and phase-specific C/N ratio created by source separation. In the optimized one-day cycle, the urine feed provided a low-carbon, N-rich condition, with a bioavailable COD/TAN ratio of 0.77 g COD g⁻¹ N. In contrast, the blackwater feed provided a C-rich condition, with a bioavailable COD/TAN ratio of 27 g COD g⁻¹ N. This configuration therefore supports daytime TAN oxidation and nitrite accumulation under low-C/N urine-fed conditions, maintains NOB suppression, and enables nighttime nitrite reduction under higher-C/N blackwater-fed conditions.

### 3.3. Long-Term Dynamics of the Microalgae–Bacteria System Under Varying FA and FNA Conditions

The 30-day simulation was used to evaluate whether the source-separated diurnal strategy remained stable beyond a single operational cycle. Simulation results predicted repeatable nitrogen and organic carbon removal and biomass distribution (Figure 3). Over cycles 21–30, mean post-urine TAN reached 173 mg N L⁻¹ after urine addition and decreased to 28 mg N L⁻¹ by the cycle end. NO₂⁻-N transiently accumulated during the light phase, with a mean end-of-light-phase concentration of 34 mg N L⁻¹ and decreased to near zero by the end of the dark phase. The 30-day pH ranged from 6.0 to 9.9, and late-cycle FA and FNA maxima were 26 mg NH₃-N L⁻¹ and 0.082 mg HNO₂-N L⁻¹, respectively.

**Fig. 3.**
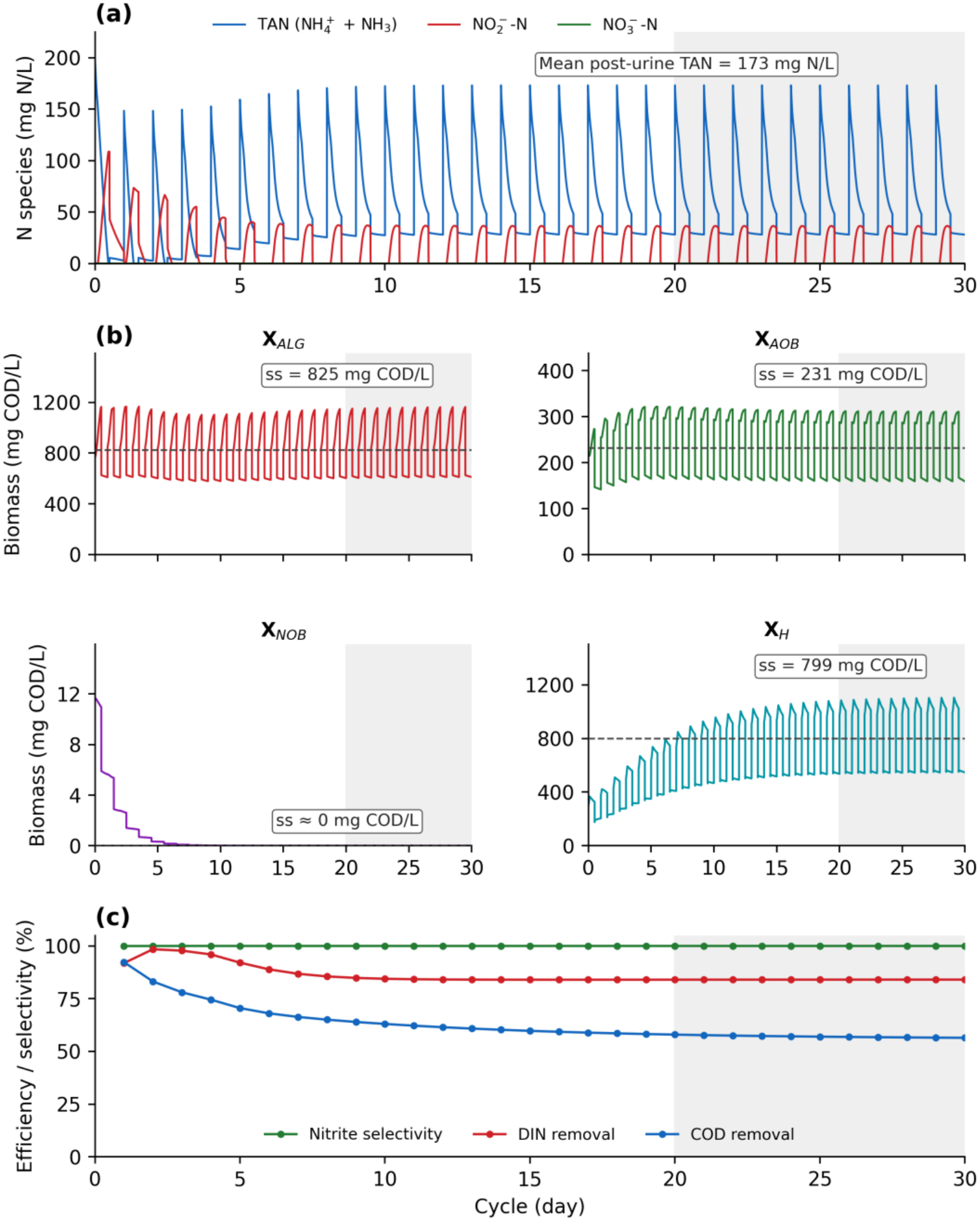
Long-term dynamics of the algal–bacterial SBR over 30 daily cycles. (a) Concentration of nitrogen species: total ammonium nitrogen (TAN, sum of NH₄⁺-N and NH₃-N), nitrite (NO₂⁻-N) and nitrate (NO₃⁻-N). (b) Biomass concentrations of algae (XALG), heterotrophs (XH), ammonium-oxidizing bacteria (XAOB) and nitrite-oxidizing bacteria (XNOB); dashed horizontal lines and white boxes mark the steady-state level of each population, computed as the mean of the last 10 cycles. (c) Per-cycle treatment performance: end-of-light-phase nitrite accumulation ratio NO₂⁻/(NO₂⁻ + NO₃⁻), DIN removal and COD removal. The shaded region (cycles 21–30) indicates the period used to calculate the mean treatment responses.

The biomass fractions converged to a stable functional structure (Figure 3b). Microalgae averaged 825 mg COD L⁻¹, while AOB were retained at 231 mg COD L⁻¹ to support continued TAN oxidation. Heterotrophic biomass averaged 799 mg COD L⁻¹ for organic carbon removal and dark-phase nitrite reduction. In contrast, NOB declined to near zero after start-up. The end-of-light-phase nitrite selectivity, NO₂⁻/(NO₂⁻ + NO₃⁻), was approximately 100%. Steady-state treatment performance with a stabilized biomass composition showed mean DIN removal of 84% and COD removal of 57% over cycles 21–30 (Figure 3c). The long-term simulation retained the desired algal-AOB-heterotrophic community with low NOB abundance.

### 3.4. Sensitivity analysis

All 450 Morris cases completed 30 cycles. The algal retention fraction ranked highest for DIN removal (μ* = 0.79), COD removal (μ* = 0.70), and the algal-to-bacterial biomass ratio (μ* = 0.89; Fig. 4). The maximum AOB growth rate ranked highest for peak FNA (μ* = 0.40). The bootstrap intervals of the two highest-ranked inputs overlapped for peak FNA. In the analysis of 28 trajectories, the algal retention fraction ranked highest for peak FNA. For DIN removal, COD removal, and the algal-to-bacterial biomass ratio, the leading inputs were the same as in the full 30-trajectory analysis.

**Fig. 4.**
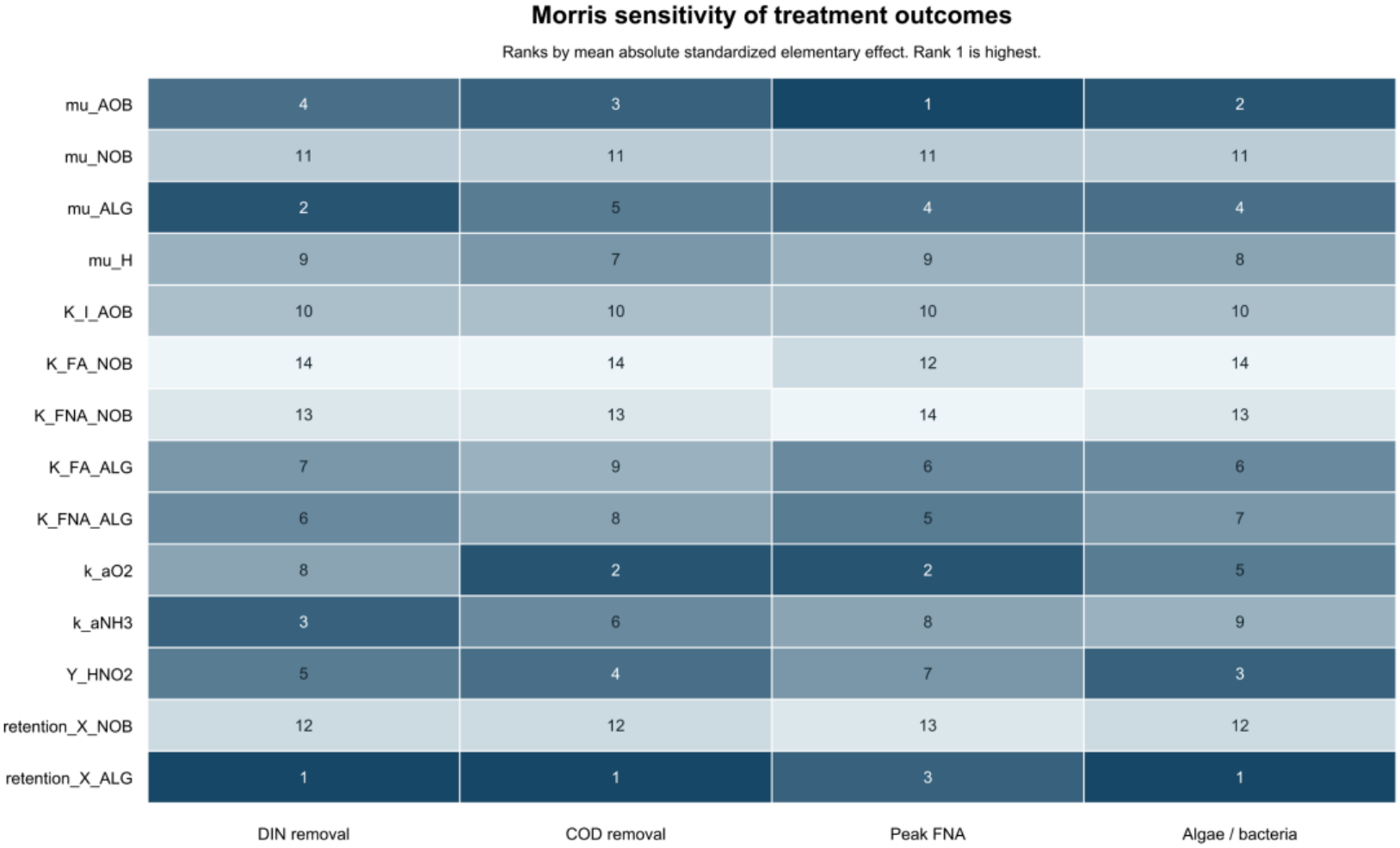
Parameter ranks by mean absolute standardized Morris effect (μ*). Rank 1 indicates the largest effect within each response.

In cycle 30, the first functional principal component explained 97% of TAN profile variance, 97% of dissolved oxygen profile variance, and 67% of FNA profile variance. The algal retention fraction ranked highest for all three component scores.

## 4. Energy Analysis and Decentralized Treatment Potential

### 4.1. Comparison with Existing Technologies

The proposed algal-bacterial SBR operates without forced mechanical aeration. Instead, dissolved oxygen is supplied by algal photosynthesis together with passive atmospheric gas transfer. To compare this configuration with conventional mechanically aerated systems, an equivalent aeration demand was estimated as a conservative upper bound (Table 1). Gross biological oxygen consumption was integrated over both phases, weighted by reactor volume, normalized to 437 L of influent per cycle and averaged over cycles 21–30.

**Table 1.** Energy consumption, treatment cost and nitrogen loading rate (NLR) for selected wastewater treatment technologies. NLR is reported on a per-reactor-volume basis. n.r. = not reported in the cited source; n.a. = not applicable (non-volumetric process).

| Treatment system | Energy (kWh/m<sup>3</sup>) | Cost (\$/m<sup>3</sup>) | NLR (kg N m<sup>3</sup> d<sup>-1</sup>) | Key characteristic | References |
|---|---|---|---|---|---|
| Algal–bacterial SBR (this study) | 0.07–0.09 | \$0.012–\$0.016 | 0.08 | No modeled forced aeration; conditional aeration-equivalent estimate. |  |
| High-rate algal pond (HRAP) | 0.06–0.25 | \$0.010–\$0.044<sup>a</sup> | 0.01–0.08 | Decentralized; low-energy; relies on algal photosynthesis; large area footprint. | (Mehrabadi et al., 2015; Mohsenpour et al., 2021) |
| Decentralised package plant, Thailand | 0.363 | ~\$0.02 | n.r. | Requires grid connection and mechanical infrastructure | (Prateep Na Talang et al., 2022) |
| Aerobic granular sludge (AGS) | 0.17 | \$0.029<sup>a</sup> | 0.17<sup>b</sup> | Compact; still requires continuous mechanical aeration | (Pronk et al., 2015) |
| Conventional activated sludge (CAS) | 0.35–0.6 | \$0.061–\$0.104<sup>a</sup> | 0.05–0.15 | Long-established but aeration-intensive. | (Liu et al., 2023; Tchobanoglous et al., 2014) |
| Membrane bioreactor (MBR) | 0.8–2.0 | \$0.14–\$0.35 | 0.15–0.30 | High energy; requires skilled operation and maintenance. | (Judd, 2008; Meng et al., 2009) |
| Gravity-driven membrane (GDM) | 1.6–2.3<sup>c</sup> | \$0.36–\$0.43 | n.r. | Decentralized; energy dominated by aeration (70–83 %). | (Shami & Wu, 2021) |
| Electrocoagulation (EC) | 33 | \$5.69 | n.a. | Very high energy; unsuitable for low-resource settings. | (Sameh et al., 2020) |

<sup>a</sup> Cost back-calculated from reported energy at \$0.17 kWh<sup>−1</sup> when not given in the cited source.
<sup>b</sup> Value reported by Pronk et al. (2015) as the maximum volumetric conversion rate at the full-scale Garmerwolde plant. At steady-state operation, NLR is approximately equal to the conversion rate.
<sup>c</sup> Energy estimated from cost (\$0.36-\$0.43 m<sup>−3</sup>), electricity price (\$0.15 kWh<sup>−1</sup>), and aeration share (~70-83%).
This study: gross biological O<sub>2</sub> consumption integrated over both phases and normalized to treated influent volume (mean cycles 21–30) = 0.47 kg O<sub>2</sub> m<sup>−3</sup>. NLR was calculated from influent TAN mass per cycle: urine 72 g N d<sup>−1</sup> plus blackwater 4.9 g N d<sup>−1</sup>.

In the long-term simulation, gross biological oxygen consumption was 0.47 kg O₂ m⁻³. At an oxygen transfer efficiency of 5-6.5 kg O₂ kWh⁻¹ and an electricity cost of $0.17 kWh⁻¹, the equivalent aeration energy and cost are 0.07–0.09 kWh m⁻³ and $0.012–0.016 m⁻³, respectively. These values represent an upper-bound comparison because the simulated system does not apply forced aeration, and part of the oxygen demand is offset internally by photosynthetic oxygen production and anoxic nighttime nitrite reduction. At a treatment scale of 10 m³ d⁻¹, the equivalent aeration demand is 0.7–0.9 kWh d⁻¹. Assuming a photovoltaic yield of 0.5-0.8 kWh m⁻² d⁻¹, this aeration-equivalent load would require 1-2 m² of PV panel area. This PV estimate is only an order-of-magnitude comparison; site-specific mixing, pumping, control loads, battery/inverter losses, and cloudy-period storage would need to be added in a full engineering design.

The reactor was loaded daily with 12 L of urine (6000 mg TAN L⁻¹) and 425 L of blackwater (11.54 mg TAN L⁻¹). These streams delivered 72 g TAN d⁻¹ from urine and 4.9 g TAN d⁻¹ from blackwater, giving a total influent TAN load of 77 g N per cycle. When normalized to the maximum working volume after feeding (919 L), the conservative NLR was 0.08 kg N m⁻³ d⁻¹. Table 1 benchmarks this NLR and the equivalent aeration energy against centralized and decentralized alternatives. In terms of treatment intensity, the proposed system operated at an NLR of 0.08 kg N m⁻³ d⁻¹, which falls within the conventional activated-sludge range and near the upper range reported for high-rate algal ponds. The comparison is based on equivalent aeration energy rather than total measured energy consumption.

### 4.2. Engineering Implications and Decentralized Suitability

A key process configuration parameter is the retained reactor volume (Vini), because it determines the dilution of urine and blackwater feeds and therefore the peak FA-FNA exposure in an operational cycle. In the baseline scenario, Vini of 482 L produced a mean post-urine TAN concentration of 173 mg N L⁻¹, with an HRT of 1.62 d. Thus, the reactor footprint, source-separated feed volumes, and FA-FNA stressor concentrations are hydraulically linked parameters. Source separation provides a urine feed with a low-C/N ratio that supports TAN oxidation during the urine-fed light phase. Mean light-phase TAN decreased by 125 mg N L⁻¹; this includes processes other than ammonia oxidation. Alkalinity is replenished by denitrification and blackwater addition. The blackwater feed provided 231 mg CaCO₃ L⁻¹ alkalinity and 11.54 mg TAN L⁻¹, corresponding to an alkalinity-to-TAN ratio of 20 mg CaCO₃ per mg TAN-N.

The baseline case used an SRT of 60 d, simulated as a daily biosolid wasting fraction of 1.7% d⁻¹. Lower target SRTs were simulated by increasing the daily wasting fraction while keeping Vini, feed volumes, and other stoichiometric and kinetic parameters unchanged (Table 2). Simulation results show that lowering SRT mainly shifted the system toward greater solids wasting, higher organic COD removal, and greater daytime NO₂⁻-N accumulation, while only slightly reducing nitrogen removal efficiency. DIN removal decreased from 84% at SRT = 60 d to 80% at SRT = 10 d, whereas COD removal increased from 56% to 70%. The post-urine TAN peak remained within a narrow range of 173–180 mg N L⁻¹, while the end-of-day NO₂⁻-N peak increased from 34 to 41 mg N L⁻¹. End-cycle residual NO₂⁻-N remained near zero in all scenarios, and end-of-light-phase NO₂⁻ selectivity remained approximately 100%.

**Table 2.** Effect of lowering the target wasting SRT while keeping the reactor design and source-separated feeding strategy unchanged. Values are cycle-30 results.

| Target SRT (d) | Post-urine TAN (mg N L<sup>−1</sup>) | End-day NO<sub>2</sub><sup>−</sup>-N (mg N L<sup>−1</sup>) | End-cycle residual NO<sub>2</sub><sup>−</sup>-N (mg N L<sup>−1</sup>) | DIN removal (%) | COD removal (%) | NO<sub>2</sub><sup>−</sup> selectivity (%) |
|---|---|---|---|---|---|---|
| 60 | 173 | 34 | 0.00007 | 84 | 56 | 100 |
| 30 | 175 | 37 | 0.00008 | 83 | 60 | 100 |
| 20 | 176 | 38 | 0.00009 | 82 | 63 | 100 |
| 10 | 180 | 41 | 0.0001 | 80 | 70 | 100 |

For decentralized operation, SRT selection represents a trade-off between treatment performance and biosolids management. Decreasing SRT directly increases biosolids wasting and biomass harvesting. This can improve COD polishing and increase recoverable algal-bacterial solids, but it also requires more frequent sludge collection, stabilization, storage, or reuse management. Therefore, long SRT operation is more suitable for low-maintenance decentralized treatment, whereas lower SRT operation is more appropriate only where planned biosolids recovery infrastructure is available.

At the 60 d SRT, selective retention and limited wasting allowed the long-term biomass to stabilize with similar microalgal and heterotrophic fractions. The harvested solids can therefore be considered an algal-bacterial co-product, with potential for local nutrient recovery after appropriate pathogen and contaminant controls. Overall, the combined absence of forced aeration, limited chemical demand, source-separated operation, and recoverable biomass supports experimental evaluation of the suitability of this proposed operational strategy for decentralized onsite treatment in resource-constrained settings.

## 5. Conclusions

In this study, a mechanistic algal-bacterial SBR model was developed to link FA/FNA-mediated microbial interactions with diurnal operation and evaluate conditions for consortium design. The model revealed that the combined effects of FA and FNA can create a selective microbial environment in which AOB and microalgae remain active while NOB are suppressed, thereby favoring nitrite accumulation over complete nitrification. Coupling this intrinsic microbial selectivity with diurnal source-separated feeding further enabled TAN oxidation during the light phase and anoxic nitrite reduction during the dark phase, providing a pathway for nitrogen removal without mechanical aeration or external chemical dosing. Mean DIN and COD removal over cycles 21–30 were 84% and 57%, respectively.

Further model simulations showed how SRT influenced the trade-off between treatment performance and biomass management under the specified operating conditions. Shorter SRTs increased biomass wasting and organic COD removal with a reduction in DIN removal, indicating that SRT can be optimized according to operational objectives. Morris screening and functional principal component analysis identified algal retention as an influential control on treatment outcomes and time-dependent consortium dynamics. The algal retention fraction ranked highest for DIN removal, COD removal, and the algal-to-bacterial biomass ratio. The model combines predictions of microbial interactions with parameter screening to guide experimental evaluation and optimization of algal–bacterial consortia.

## Acknowledgement

This study was financially supported by the Water Resources Research Institute Program – United States Geological Survey (G21AP10625).

## Authors Contributions

**Pourya Alipouratmianlu-** Conceptualization, methodology, investigation, writing-original draft, writing-review and editing

**Rishabh Shukla-** Methodology, investigation, writing-review and editing

**Zhiyue Wang-** Conceptualization, investigation, writing-original draft, writing-review and editing, supervision, project administration, and funding acquisition

## Notes

### Competing Interest Statement

The authors have declared no competing interest.

