## Supplementary Material for "A Dual Stress Strategy for Stabilizing Microalgae–Bacteria Consortia in Onsite Wastewater Treatment"

*Corresponding author: Email: zhiyue@hawaii.edu

### Supplementary Model Matrix

#### Table S1. State variables

| State | Description | Unit |
| --- | --- | --- |
| S_NH4 | Dissolved ammonium nitrogen | mg N/L |
| S_NH3 | Dissolved free ammonia nitrogen | mg N/L |
| S_NO3 | Dissolved nitrate nitrogen | mg N/L |
| S_NO2 | Dissolved nitrite nitrogen | mg N/L |
| S_CO2 | Dissolved carbon dioxide carbon | mg C/L |
| S_HCO3 | Dissolved bicarbonate carbon | mg C/L |
| S_CO3 | Dissolved carbonate carbon | mg C/L |
| S_PO4 | Dissolved phosphate phosphorus | mg P/L |
| S_O2 | Dissolved oxygen | mg O2/L |
| S_H | Hydrogen ion concentration | mol/L |
| S_OH | Hydroxide ion concentration | mol/L |
| S_S | Readily biodegradable soluble COD | mg COD/L |
| S_I | Soluble inert COD | mg COD/L |
| X_ALG | Microalgal biomass | mg COD/L |
| X_S | Slowly biodegradable particulate COD | mg COD/L |
| X_I | Particulate inert COD | mg COD/L |
| X_H | Heterotrophic biomass | mg COD/L |
| X_AOB | Ammonia-oxidizing bacterial biomass | mg COD/L |
| X_NOB | Nitrite-oxidizing bacterial biomass | mg COD/L |

#### Table S2. Reactor operation and influent composition

| Item | Value used | Unit | Source/reference |
| --- | --- | --- | --- |
| Retained reactor volume, V_ini | 482 | L | - |
| Urine feed volume, V_urine | 12 | L/cycle | - |
| Blackwater/greywater feed volume, V_black | 424.6 | L/cycle | - |
| Maximum working volume after feeding | 918.6 | L | - |
| Daily decant volume | 436.6 | L/cycle | - |
| Day length | 12 | h | - |
| Night length | 12 | h | - |
| Urine TAN | 6000 | mg N/L | (Larsen et al., 2021; Maurer et al., 2006; Udert et al., 2006) |
| Urine S_NH4 | 4291.52 | mg N/L | (Larsen et al., 2021; Maurer et al., 2006; Udert et al., 2006) |
| Urine S_NH3 | 1708.48 | mg N/L | (Larsen et al., 2021; Maurer et al., 2006; Udert et al., 2006) |
| Urine S_PO4 | 500 | mg P/L | (Larsen et al., 2021; Maurer et al., 2006; Udert et al., 2006) |
| Urine total COD | 5333.33 | mg COD/L | (Maurer et al., 2006; Udert et al., 2006) |
| Urine S_S / S_I / X_S / X_I | 4000 / 533.33 / 640 / 160 | mg COD/L | (Roeleveld & Van Loosdrecht, 2002) |
| Urine total inorganic carbon | 2533.33 | mg C/L | (Maurer et al., 2006; Udert et al., 2006) |
| Urine S_CO2 / S_HCO3 / S_CO3 | 5.82 / 2426.37 / 101.15 | mg C/L | (Larsen et al., 2021; Maurer et al., 2006; Udert et al., 2006) |
| Blackwater TAN | 11.54 | mg N/L | (Eshetu Moges et al., 2018; Hernández Leal et al., 2011; Malila et al., 2019; Wang et al., 2023) |

| Item | Value used | Unit | Source/reference |
| --- | --- | --- | --- |
| Blackwater S_NH4 | 10.49 | mg N/L | (Eshetu Moges et al., 2018; Hernández Leal et al., 2011; Malila et al., 2019; Wang et al., 2023) |
| Blackwater S_NH3 | 1.05 | mg N/L | (Eshetu Moges et al., 2018; Hernández Leal et al., 2011; Malila et al., 2019; Wang et al., 2023) |
| Blackwater S_PO4 | 3.08 | mg P/L | (Eshetu Moges et al., 2018; Hernández Leal et al., 2011; Malila et al., 2019; Wang et al., 2023) |
| Blackwater total COD | 400 | mg COD/L | (Eshetu Moges et al., 2018; Hernández Leal et al., 2011; Malila et al., 2019; Wang et al., 2023) |
| Blackwater S_S / S_I / X_S / X_I | 96 / 24 / 220 / 60 | mg COD/L | (Roeleveld & Van Loosdrecht, 2002) |
| Blackwater total inorganic carbon | 55.31 | mg C/L | (Eshetu Moges et al., 2018; Hernández Leal et al., 2011; Malila et al., 2019; Wang et al., 2023) |
| Blackwater S_CO2 / S_HCO3 / S_CO3 | 0.52 / 54.22 / 0.57 | mg C/L | (Eshetu Moges et al., 2018; Hernández Leal et al., 2011; Malila et al., 2019; Wang et al., 2023) |
| Blackwater alkalinity basis | 230.77 | mg CaCO3/L | (Eshetu Moges et al., 2018; Hernández Leal et al., 2011; Malila et al., 2019; Wang et al., 2023) |

#### Table S3. Kinetic, inhibition, equilibrium, and operational parameters

| Group | Parameter | Name | Value used | Reference value/range | Unit | Source/reference |
| --- | --- | --- | --- | --- | --- | --- |
| AOB | µ_AOB | Maximum AOB specific growth rate | 1.15 | 0.2-1.6 | d-1 | (Sathyamoorthy et al., 2013) |
| AOB | K_O2X_AOB | AOB oxygen half-saturation constant | 0.5 | - | mg O2/L | (Soliman & Eldyasti, 2018) |
| AOB | K_NH4X | AOB ammonium half-saturation constant | 0.5 | - | mg N/L | (Soliman & Eldyasti, 2018) |
| AOB | K_CX | AOB inorganic carbon half-saturation constant | 0.5 | - | mg C/L | (Mohammed & Xiwu, 2015) |
| AOB | k_respX_AOB | AOB endogenous respiration rate | 0.05 | - | d-1 | (Reichert et al., 2001) |
| AOB | k_deathX_AOB | AOB decay rate | 0.1 | - | d-1 | (Sathyamoorthy et al., 2013) |
| AOB | Y_AOB | AOB biomass yield | 0.6 | 0.11-0.21 / 0.62 | mg COD/mg N | (Sathyamoorthy et al., 2013) |
| NOB | µ _NOB | Maximum NOB specific growth rate | 0.35 | 0.2-2.6 | d-1 | (Sathyamoorthy et al., 2013) |
| NOB | K_O2X_NOB | NOB oxygen half-saturation constant | 0.5 | - | mg O2/L | (Henze et al., 2015) |
| NOB | K_NO2X_NOB | NOB nitrite half-saturation constant | 0.5 | - | mg N/L | (Henze et al., 2015) |
| NOB | K_CNOB | NOB inorganic carbon half-saturation constant | 0.5 | - | mg C/L | (Mohammed & Xiwu, 2015) |

| Group | Parameter | Name | Value used | Reference value/range | Unit | Source/reference |
|---|---|---|---|---|---|---|
| NOB | K_INH4 | NOB ammonium inhibition constant | 5 | - | mg N/L | (Henze et al., 2015) |
| NOB | K_I_NOB | Nitrite Haldane inhibition constant | 235 | - | mg N/L | N/A |
| NOB | k_respX_NOB | NOB endogenous respiration rate | 0.05 | - | $d^{-1}$ | (Reichert et al., 2001) |
| NOB | k_deathX_NOB | NOB decay rate | 0.1 | 0.08-0.20 | $d^{-1}$ | (Sathyamoorthy et al., 2013) |
| NOB | Y_NOB | NOB biomass yield | 0.05 | 0.05-0.10/0.13 | mg COD/mg N | (Sathyamoorthy et al., 2013) |
| Microalgae | µ _ALG | Maximum microalgal specific growth rate | 1.85 | 2.5 +/- 0.05 | $d^{-1}$ | (Casagli et al., 2021) |
| Microalgae | K_CALG | Microalgal inorganic carbon half-saturation constant | 0.004 | - | mg C/L | (Casagli et al., 2021) |
| Microalgae | I_CO2_ALG | CO2 inhibition/limitation coefficient for algae | 120 | - | mg C/L | Silva and Pirt, 1984 |
| Microalgae | K_NALG | Microalgal nitrogen half-saturation constant | 0.1 | - | mg N/L | (Reichert et al., 2001) |
| Microalgae | K_PALG | Microalgal phosphorus half-saturation constant | 0.02 | - | mg P/L | (Reichert et al., 2001) |
| Microalgae | K_$O_2$_ALG | Microalgal oxygen inhibition/limitation constant | 0.2 | - | mg O2/L | (Reichert et al., 2001) |
| Microalgae | k_resp_ALG | Microalgal respiration rate | 0.1 | - | $d^{-1}$ | (Reichert et al., 2001) |
| Microalgae | k_death_ALG | Microalgal decay rate | 0.05 | - | $d^{-1}$ | (Reichert et al., 2001) |
| Microalgae | Y_ALG | Algal decay/product conversion coefficient | 0.62 | - | mg COD/mg COD | Assumed this |
| Microalgae | f_ALG | Inert fraction from algal decay | 0.1 | - | - | (Reichert et al., 2001) |
| Heterotrophs | µ _H | Maximum heterotrophic specific growth rate | 11 | - | $d^{-1}$ | (Casagli et al., 2021) |
| Heterotrophs | K_$O_2$H | Heterotrophic oxygen half-saturation constant | 0.2 | - | mg O2/L | (Casagli et al., 2021) |
| Heterotrophs | K_NH | Heterotrophic nitrogen half-saturation constant | 0.05 | - | mg N/L | (Casagli et al., 2021) |
| Heterotrophs | K_SH | Readily biodegradable substrate half-saturation constant | 4 | 4-20 | mg COD/L | (Casagli et al., 2021); Ortiz Ruiz, 2021 |
| Heterotrophs | K_$NO_2$Hanox | Nitrite half-saturation constant for anoxic heterotrophs | 0.5 | - | mg N/L | (Reichert et al., 2001) |
| Heterotrophs | K_$NO_3$Hanox | Nitrate half-saturation constant for anoxic heterotrophs | 5.0 | - | mg N/L | (Reichert et al., 2001) |
| Heterotrophs | k_respH | Heterotrophic endogenous respiration rate | 0.3 | - | $d^{-1}$ | (Reichert et al., 2001) |
| Heterotrophs | k_deathH | Heterotrophic decay rate | 0.15 | - | $d^{-1}$ | Calibrated |

| Group | Parameter | Name | Value used | Reference value/range | Unit | Source/reference |
|---|---|---|---|---|---|---|
| Heterotrophs | eta_H | Anoxic correction factor for heterotrophic growth | 0.85 | - | - | (Gujer et al., 1999) |
| Heterotrophs | Y_H | Aerobic heterotrophic yield | 0.6 | - | mg COD/mg COD | (Reichert et al., 2001) |
| Heterotrophs | $Y\_HNO_2$ | Anoxic heterotrophic yield on nitrite | 0.3 | - | mg COD/mg COD | (Reichert et al., 2001) |
| Heterotrophs | $Y\_HNO_3$ | Anoxic heterotrophic yield on nitrate | 0.5 | - | mg COD/mg COD | (Reichert et al., 2001) |
| Hydrolysis | k_HYD | Hydrolysis rate constant | 3 | - | $d^{-1}$ | (Reichert et al., 2001); Wagner et al., 2016 |
| Hydrolysis | Y_HYD | Hydrolysis conversion coefficient | 1 | - | - | (Reichert et al., 2001) |
| Hydrolysis | f_SI | Soluble inert fraction from hydrolysis | 0 | - | - | (Henze et al., 2015) |
| FA/FNA inhibition | K_FA_ALG | FA inhibition constant for microalgae | 20 | - | mg NH3/L | (Rossi et al., 2020)/Calibrated |
| FA/FNA inhibition | K_FNA_ALG | FNA inhibition constant for microalgae | 0.05 | - | mg HNO2/L | (Abbew et al., 2022)/Calibrated |
| FA/FNA inhibition | K_I_AOB | FA inhibition constant for AOB | 150 | - | mg NH3/L | (Torà et al., 2010) |
| FA/FNA inhibition | K_FNA_AOB | FNA inhibition constant for AOB | 2 | - | mg HNO2/L | (Torà et al., 2010; Zhou et al., 2011) |
| FA/FNA inhibition | K_FA_NOB | FA inhibition constant for NOB | 0.1 | - | mg NH3/L | (Zhang et al., 2018) |
| FA/FNA inhibition | K_FNA_NOB | FNA inhibition constant for NOB | 0.02 | - | mg HNO2/L | (Vadivelu et al., 2006) |
| Gas/equilibrium | $S\_O_{2sat}$ | Oxygen saturation concentration | 9 | - | mg $O_2$/L | (Weiss, 1970) |
| Gas/equilibrium | $S\_CO_{2sat}$ | Carbon dioxide saturation concentration | 0.18 | - | mg C/L | (Sander, 2023; Weiss, 1974) |
| Gas/equilibrium | $k\_aO_2$ | Oxygen gas-transfer coefficient | 3.84 | - | d-1 | (Ortiz Ruiz et al., 2021) |
| Gas/equilibrium | $k\_aCO_2$ | Carbon dioxide gas-transfer coefficient | 2.2 | - | d-1 | (Ortiz Ruiz et al., 2021) |
| Gas/equilibrium | $k\_aNH_3$ | Ammonia gas-transfer coefficient | 20 | - | d-1 | (Ortiz Ruiz et al., 2021) |
| Gas/equilibrium | k_eq1 / k_eq2 / k_eq3 / k_eqw | Fast equilibrium-rate constants | 100 / 100 / 100 / 100 | - | d-1 | - |
| Gas/equilibrium | kEQ1 | CO2/HCO3 equilibrium constant | 4.47e-7 | - | - | - |
| Gas/equilibrium | kEQ2 | HCO3/CO3 equilibrium constant | 4.68e-11 | - | - | - |
| Gas/equilibrium | kEQ3 | NH4/NH3 equilibrium constant | 5.62e-10 | - | - | - |

| Group | Parameter | Name | Value used | Reference value/range | Unit | Source/reference |
|---|---|---|---|---|---|---|
| Gas/equilibrium | kEQw | Water ionization equilibrium constant | 1e-14 | - | - | - |
| Light/operation | I_day | Incident light intensity during the light phase | 235 | - | microE/m2/s | (Masojídek et al., 2022) |
| Light/operation | K_I_light | Light half-saturation constant | 50 | - | microE/m2/s | (Ji et al., 2017; Wu & Merchuk, 2001) |
| Light/operation | duration_day | Light-phase duration | 0.5 | - | d | - |
| Light/operation | T | Diurnal temperature | 17–23 | - | °C | - |
| Light/operation | K_shade | Self-shading coefficient | 0.0002 | - | L/mg COD | - |
| Light/operation | η_PSI | Photosynthetic correction factor | 1 | - | - | - |
| Temperature | T_ref | Reference temperature | 20 | - | °C | - |
| Temperature | Q10,MBT | Bacterial temperature factor | 1.5 | - | - | - |
| Temperature | Q10,FST | Algal temperature factor | 2 | - | - | - |
| Operation | SRT | Nominal solids retention time | 60 | - | d | - |
| Operation | retention_X_ALG | Algal retention fraction at decanting | 0.76 | - | - | - |
| Operation | retention_X_AOB | AOB retention fraction at decanting | 0.985 | - | - | - |
| Operation | retention_X_NOB | NOB retention fraction at decanting | 0.55 | - | - | - |
| Operation | retention_X_H | Heterotroph retention fraction at decanting | 0.99 | - | - | - |
| Operation | retention_X_S / X_I | Particulate retention fractions at decanting | 0.9 / 0.9 | - | - | - |

Temperature followed $T(t) = 20 + 3 \cos[2\pi(t - 0.375)]$, with t in days. The temperature factors were $f\_T,MBT = 1.5^{((T - 20)/10)}$ and $f\_T,FST = 2^{((T - 20)/10)}$.

#### Table S4. Stoichiometric parameters

| Category | Parameter | Name/description | Value used | Reference value/range | Unit | Source/reference |
|---|---|---|---|---|---|---|
| Yield coefficient | Y_AOB | AOB biomass yield | 0.6 | 0.11-0.21 / 0.62 | mg COD/mg N | (Sathyamoorthy et al., 2013) |
| Yield coefficient | Y_NOB | NOB biomass yield | 0.05 | 0.05-0.10/0.13 | mg COD/mg N | (Sathyamoorthy et al., 2013) |
| Yield coefficient | Y_H | Aerobic heterotrophic yield | 0.6 | - | mg COD/mg COD | (Reichert et al., 2001) |
| Yield coefficient | $Y\_HNO_2$ | Anoxic heterotrophic yield on nitrite | 0.3 | - | mg COD/mg COD | (Reichert et al., 2001) |

| Category | Parameter | Name/description | Value used | Reference value/range | Unit | Source/reference |
|---|---|---|---|---|---|---|
| Yield coefficient | $Y\_HNO_3$ | Anoxic heterotrophic yield on nitrate | 0.5 | - | mg COD/mg COD | (Reichert et al., 2001) |
| Yield coefficient | Y_HYD | Hydrolysis conversion coefficient | 1 | - | - | (Reichert et al., 2001) |
| Yield coefficient | Y_ALG | Algal decay/product conversion coefficient | 0.62 | - | mg COD/mg COD | - |
| Fraction | f_XI | Inert fraction from bacterial decay/endogenous respiration | 0.1 | - | - | (Reichert et al., 2001) |
| Fraction | f_ALG | Inert fraction from algal endogenous respiration/decay | 0.1 | - | - | (Reichert et al., 2001) |
| Fraction | f_SI | Soluble inert fraction from hydrolysis | 0 | - | - | (Henze et al., 2015) |
| Bacterial biomass composition | i_NBM | Nitrogen content of bacterial biomass | 0.075 | - | g N/g COD | (Reichert et al., 2001) |
| Bacterial biomass composition | i_CBM | Carbon content of bacterial biomass | 0.323 | - | g C/g COD | (Reichert et al., 2001) |
| Bacterial biomass composition | i_PBM | Phosphorus content of bacterial biomass | 0.018 | - | g P/g COD | (Reichert et al., 2001) |
| Bacterial biomass composition | i_OBM | Oxygen content of bacterial biomass | 0.155 | - | g O/g COD | (Reichert et al., 2001) |
| Bacterial biomass composition | i_HBM | Hydrogen content of bacterial biomass | 0.060 | - | g H/g COD | (Reichert et al., 2001) |
| Algal biomass composition | i_NALG | Nitrogen content of microalgal biomass | 0.065 | - | g N/g COD | (Reichert et al., 2001) |
| Algal biomass composition | i_CALG | Carbon content of microalgal biomass | 0.387 | - | g C/g COD | (Reichert et al., 2001) |
| Algal biomass composition | i_PALG | Phosphorus content of microalgal biomass | 0.010 | - | g P/g COD | (Reichert et al., 2001) |
| Algal biomass composition | i_OALG | Oxygen content of microalgal biomass | 0.538 | - | g O/g COD | (Reichert et al., 2001) |
| Algal biomass composition | i_HALG | Hydrogen content of microalgal biomass | 0.075 | - | g H/g COD | (Reichert et al., 2001) |
| Readily biodegradable COD composition | i_NSS | Nitrogen content of S_S | 0.034 | - | g N/g COD | (Reichert et al., 2001) |
| Readily biodegradable COD composition | i_CSS | Carbon content of S_S | 0.318 | - | g C/g COD | (Reichert et al., 2001) |
| Readily biodegradable COD composition | i_PSS | Phosphorus content of S_S | 0.005 | - | g P/g COD | (Reichert et al., 2001) |
| Readily biodegradable COD composition | i_OSS | Oxygen content of S_S | 0.156 | - | g O/g COD | (Reichert et al., 2001) |
| Readily biodegradable COD composition | i_HSS | Hydrogen content of S_S | 0.045 | - | g H/g COD | (Reichert et al., 2001) |
| Slow particulate COD composition | i_NXS | Nitrogen content of X_S | 0.034 | - | g N/g COD | (Reichert et al., 2001) |

| Category | Parameter | Name/description | Value used | Reference value/range | Unit | Source/reference |
|---|---|---|---|---|---|---|
| Slow particulate COD composition | i_CXS | Carbon content of X_S | 0.310 | - | g C/g COD | (Reichert et al., 2001) |
| Slow particulate COD composition | i_PXS | Phosphorus content of X_S | 0.005 | - | g P/g COD | (Reichert et al., 2001) |
| Soluble inert COD composition | i_NSI | Nitrogen content of S_I | 0.016 | - | g N/g COD | (Reichert et al., 2001) |
| Soluble inert COD composition | i_CSI | Carbon content of S_I | 0.300 | - | g C/g COD | (Reichert et al., 2001) |
| Soluble inert COD composition | i_PSI | Phosphorus content of S_I | 0.005 | - | g P/g COD | (Reichert et al., 2001) |
| Particulate inert COD composition | i_NXI | Nitrogen content of X_I | 0.016 | - | g N/g COD | (Reichert et al., 2001) |
| Particulate inert COD composition | i_CXI | Carbon content of X_I | 0.327 | - | g C/g COD | (Reichert et al., 2001) |
| Particulate inert COD composition | i_PXI | Phosphorus content of X_I | 0.005 | - | g P/g COD | (Reichert et al., 2001) |
| Particulate inert COD composition | i_OXI | Oxygen content of X_I | 0.400 | - | g O/g COD | (Reichert et al., 2001) |
| Particulate inert COD composition | i_HXI | Hydrogen content of X_I | 0.070 | - | g H/g COD | (Reichert et al., 2001) |

#### Table S5. Elemental composition grouped summary

| Group | Parameter | Name | Value used | Unit | Source/reference |
|---|---|---|---|---|---|
| Bacteria | i_NBM / i_CBM / i_PBM | N, C, and P content of bacterial biomass | 0.075 / 0.323 / 0.018 | g element/g COD | (Reichert et al., 2001) |
| Bacteria | i_OBM / i_HBM | O and H content of bacterial biomass | 0.155 / 0.060 | g element/g COD | (Reichert et al., 2001) |
| Soluble inert COD | i_NSI / i_CSI / i_PSI | N, C, and P content of soluble inert COD | 0.016 / 0.300 / 0.005 | g element/g COD | (Reichert et al., 2001) |
| Slow particulate COD | i_NXS / i_CXS / i_PXS | N, C, and P content of slowly biodegradable particulate COD | 0.034 / 0.310 / 0.005 | g element/g COD | (Reichert et al., 2001) |
| Readily biodegradable COD | i_NSS / i_CSS / i_PSS | N, C, and P content of readily biodegradable COD | 0.034 / 0.318 / 0.005 | g element/g COD | (Reichert et al., 2001) |
| Readily biodegradable COD | i_HSS / i_OSS | H and O content of readily biodegradable COD | 0.045 / 0.156 | g element/g COD | (Reichert et al., 2001) |
| Inert particulate COD | i_NXI / i_CXI / i_PXI | N, C, and P content of particulate inert COD | 0.016 / 0.327 / 0.005 | g element/g COD | (Reichert et al., 2001) |
| Inert particulate COD | i_HXI / i_OXI | H and O content of particulate inert COD | 0.070 / 0.400 | g element/g COD | (Reichert et al., 2001) |
| Algae | i_NALG / i_CALG / i_PALG | N, C, and P content of microalgal biomass | 0.065 / 0.387 / 0.010 | g element/g COD | (Reichert et al., 2001) |
| Algae | i_HALG / i_OALG | H and O content of microalgal biomass | 0.075 / 0.538 | g element/g COD | (Reichert et al., 2001) |

| Group | Parameter | Name | Value used | Unit | Source/reference |
| --- | --- | --- | --- | --- | --- |
| Decay inert fraction | f_XI | Inert fraction from bacterial decay/endogenous respiration | 0.1 | - | (Reichert et al., 2001) |

#### Table S6. Implemented process rates

| No. | Process | Rate expression |
| --- | --- | --- |
| **1** | Growth of ammonia oxidizing bacteria (X_AOB) | $\rho_1 = \mu\_AOB \cdot f\_T,MBT \cdot S\_O_2/(K\_O_2,AOB + S\_O_2)$<br>$\cdot (S\_NH_4 + S\_NH_3)/(K\_NH_4,AOB + S\_NH_4 + S\_NH_3)$<br>$\cdot (S\_CO_2 + S\_HCO_3)/(K\_C,AOB + S\_CO_2 + S\_HCO_3) \cdot f\_FA,AOB \cdot f\_FNA,AOB \cdot X\_AOB$ |
| **2** | Endogenous respiration of X_AOB | $\rho_2 = k\_resp,AOB \cdot S\_O_2/(K\_O_2,AOB + S\_O_2) \cdot X\_AOB$ |
| **3** | Decay of X_AOB | $\rho_3 = k\_death,AOB \cdot X\_AOB$ |
| **4** | Growth of nitrite oxidizing bacteria (X_NOB) | $\rho_4 = \mu\_NOB \cdot f\_T,MBT \cdot S\_O_2/(K\_O_2,NOB + S\_O_2)$<br>$\cdot K\_I,NH_4/(K\_I,NH_4 + S\_NH_4 + S\_NH_3)$<br>$\cdot S\_NO_2/(K\_NO_2,NOB + S\_NO_2 + S\_NO_2^2/K\_I,NOB)$<br>$\cdot (S\_CO_2 + S\_HCO_3)/(K\_C,NOB + S\_CO_2 + S\_HCO_3) \cdot f\_FA,NOB \cdot f\_FNA,NOB \cdot X\_NOB$ |
| **5** | Endogenous respiration of X_NOB | $\rho_5 = k\_resp,NOB \cdot f\_T,MBT \cdot S\_O_2/(K\_O_2,NOB + S\_O_2) \cdot X\_NOB$ |
| **6** | Decay of X_NOB | $\rho_6 = k\_death,NOB \cdot f\_T,MBT \cdot X\_NOB$ |
| **7** | Hydrolysis | $\rho_7 = k\_HYD \cdot (X\_S/X\_H)/(Y\_HYD + X\_S/X\_H) \cdot X\_H$ |
| **8** | Chemical equilibrium $CO_2 \leftrightarrow HCO_3^-$ | $\rho_8 = k\_eq,1 \cdot (S\_CO_2 - S\_H \cdot S\_HCO_3/K\_EQ,1)$ |
| **9** | Chemical equilibrium $HCO_3^- \leftrightarrow CO_3^{2-}$ | $\rho_9 = k\_eq,2 \cdot (S\_HCO_3 - S\_H \cdot S\_CO_3/K\_EQ,2)$ |
| **10** | Chemical equilibrium $NH_4^+ \leftrightarrow NH_3$ | $\rho_{10} = k\_eq,3 \cdot (S\_NH_4 - S\_H \cdot S\_NH_3/K\_EQ,3)$ |
| **11** | Chemical equilibrium $H^+ \leftrightarrow OH^-$ | $\rho_{11} = k\_eq,w \cdot (1 - S\_H \cdot S\_OH/K\_EQ,w)$ |
| **12** | Oxygen transfer | $\rho_{12} = k\_a,O_2 \cdot (S\_O_2,sat - S\_O_2)$ |
| **13** | Carbon dioxide transfer | $\rho_{13} = k\_a,CO_2 \cdot (S\_CO_2,sat - S\_CO_2)$ |
| **14** | Ammonia transfer | $\rho_{14} = k\_a,NH_3 \cdot (-S\_NH_3)$ |
| **15** | Growth of X_ALG on $S\_NH_4$ | $\rho_{15} = \mu\_ALG \cdot f\_T,FST \cdot \eta\_PSI \cdot f\_light$<br>$\cdot (S\_CO_2 + S\_HCO_3)/(K\_C,ALG + S\_CO_2 + S\_HCO_3 + S\_CO_2^2/I\_CO_2,ALG)$<br>$\cdot (S\_NH_3 + S\_NH_4)/(K\_N,ALG + S\_NH_3 + S\_NH_4)$<br>$\cdot S\_PO_4/(K\_P,ALG + S\_PO_4) \cdot f\_FA,ALG \cdot f\_FNA,ALG \cdot X\_ALG$ |
| **16** | Growth of X_ALG on $S\_NO_3$ | $\rho_{16} = \mu\_ALG \cdot f\_T,FST \cdot \eta\_PSI \cdot f\_light$<br>$\cdot (S\_CO_2 + S\_HCO_3)/(K\_C,ALG + S\_CO_2 + S\_HCO_3 + S\_CO_2^2/I\_CO_2,ALG)$<br>$\cdot S\_NO_3/(K\_N,ALG + S\_NO_3) \cdot K\_N,ALG/(K\_N,ALG + S\_NH_3 + S\_NH_4)$<br>$\cdot S\_PO_4/(K\_P,ALG + S\_PO_4) \cdot f\_FA,ALG \cdot f\_FNA,ALG \cdot X\_ALG$ |
| **17** | Endogenous respiration of X_ALG | $\rho_{17} = k\_resp,ALG \cdot f\_T,FST \cdot S\_O_2/(K\_O_2,ALG + S\_O_2) \cdot X\_ALG$ |
| **18** | Decay of X_ALG | $\rho_{18} = k\_death,ALG \cdot f\_T,FST \cdot X\_ALG$ |
| **19** | Aerobic growth of X_H on $S\_NH_4$ | $\rho_{19} = \mu\_H \cdot f\_T,MBT \cdot S\_S/(K\_S,H + S\_S) \cdot S\_O_2/(K\_O_2,H + S\_O_2)$<br>$\cdot (S\_NH_4 + S\_NH_3)/(K\_N,H + S\_NH_3 + S\_NH_4) \cdot X\_H$ |
| **20** | Aerobic growth of X_H on $S\_NO_3$ | $\rho_{20} = \mu\_H \cdot f\_T,MBT \cdot S\_S/(K\_S,H + S\_S) \cdot S\_O_2/(K\_O_2,H + S\_O_2)$<br>$\cdot S\_NO_3/(K\_N,H + S\_NO_3) \cdot X\_H$ |
| **21** | Anoxic growth of X_H on $S\_NO_2$ | $\rho_{21} = \mu\_H \cdot \eta\_H \cdot f\_T,MBT \cdot S\_S/(K\_S,H + S\_S)$<br>$\cdot K\_O_2,H/(K\_O_2,H + S\_O_2) \cdot S\_NO_2/(K\_NO_2,H,anox + S\_NO_2) \cdot X\_H$ |
| **22** | Anoxic growth of X_H on $S\_NO_3$ | $\rho_{22} = \mu\_H \cdot \eta\_H \cdot f\_T,MBT \cdot S\_S/(K\_S,H + S\_S)$<br>$\cdot K\_O_2,H/(K\_O_2,H + S\_O_2) \cdot S\_NO_3/(K\_NO_3,H,anox + S\_NO_3) \cdot X\_H$ |
| **23** | Aerobic endogenous respiration of X_H | $\rho_{23} = k\_resp,H \cdot f\_T,MBT \cdot S\_O_2/(K\_O_2,H + S\_O_2) \cdot X\_H$ |
| **24** | Anoxic endogenous respiration of X_H | $\rho_{24} = k\_resp,H \cdot \eta\_H \cdot f\_T,MBT \cdot K\_O_2,H/(K\_O_2,H + S\_O_2)$<br>$\cdot S\_NO_3/(K\_NO_3,H,anox + S\_NO_3) \cdot X\_H$ |
| **25** | Decay of X_H | $\rho_{25} = k\_death,H \cdot f\_T,MBT \cdot X\_H$ |

The noncompetitive inhibition terms are f_FA,j = K_FA,j/(K_FA,j + FA) and f_FNA,j = K_FNA,j/(K_FNA,j + FNA) for j = AOB, NOB or ALG (K_FA,AOB = K_I,AOB). FA and FNA in these rate expressions are expressed as mg NH3/L and mg HNO2/L, respectively. The light factor is f_light = I_eff/(K_I_light + I_eff), with I_eff = I_t exp(−K_shade X_ALG), where I_t = I_day during the light phase and 0 during the dark phase.

#### Table S7a. Stoichiometric matrix: soluble state variables

| Process | $S\_NH_4$ | $S\_NH_3$ | $S\_NO_3$ | $S\_NO_2$ | $S\_CO_2$ | $S\_HCO_3$ | $S\_CO_3$ | $S\_PO_4$ | $S\_O_2$ | S_H | S_OH | S_S | S_I |
|---|---|---|---|---|---|---|---|---|---|---|---|---|---|
| 1 AOB growth | -1/Y_AOB | | | 1/Y_AOB - i_NBM | -i_CBM | | | -i_PBM | 1 - 3.43/Y_AOB | 2/(14Y_AOB) - i_NBM/14 - 2i_PBM/31 | | | |
| 2 AOB endogenous respiration | i_NBM - f_XI*i_NXI | | | | i_CBM - f_XI*i_CXI | | | i_PBM - f_XI*i_PXI | -(1 - f_XI) | -(i_NBM - f_XI*i_NXI)/14 + 2(i_PBM - f_XI*i_PXI)/31 | | | |
| 3 AOB decay | i_NBM − (1−f_XI)i_NXS − f_XI i_NXI | | | | i_CBM − (1−f_XI)i_CXS − f_XI i_CXI | | | i_PBM − (1−f_XI)i_PXS − f_XI i_PXI | | −ν_NH4/14 + (ν_NO3 + ν_NO2)/14 + 2ν_PO4/31 | | | |
| 4 NOB growth | | | 1/Y_NOB - i_NBM | -1/Y_NOB | -i_CBM | | | -i_PBM | 1 - 1.14/Y_NOB | -i_NBM/14 - 2i_PBM/31 | | | |
| 5 NOB endogenous respiration | i_NBM - f_XI*i_NXI | | | | i_CBM - f_XI*i_CXI | | | i_PBM - f_XI*i_PXI | -(1 - f_XI) | -(i_NBM - f_XI*i_NXI)/14 + 2(i_PBM - f_XI*i_PXI)/31 | | | |
| 6 NOB decay | i_NBM − (1−f_XI)i_NXS − f_XI i_NXI | | | | i_CBM − (1−f_XI)i_CXS − f_XI i_CXI | | | i_PBM − (1−f_XI)i_PXS − f_XI i_PXI | | −ν_NH4/14 + (ν_NO3 + ν_NO2)/14 + 2ν_PO4/31 | | | |
| 7 Hydrolysis | -(1-f_SI)i_NSS - f_SI*i_NSI + i_NXS | | | | i_CXS - (1-f_SI)Y_HYD*i_CSS - f_SI*Y_HYD*i_CSI | | | i_PXS - (1-f_SI)Y_HYD*i_PSS - f_SI*Y_HYD*i_PSI | | -[i_NXS - (1-f_SI)Y_HYD*i_NSS - f_SI*Y_HYD*i_NSI]/14 + 2[i_PXS - (1-f_SI)Y_HYD*i_PSS - f_SI*Y_HYD*i_PSI]/31 | | (1-f_SI)Y_HYD | f_SI*Y_HYD |
| 8 $CO_2/HCO_3$ equilibrium | | | | | -1 | 1 | | | | 1/12 | | | |
| 9 $HCO_3/CO_3$ equilibrium | | | | | | -1 | 1 | | | 1/12 | | | |
| 10 $NH_4/NH_3$ equilibrium | -1 | 1 | | | | | | | | 1/14 | | | |
| 11 Water equilibrium | | | | | | | | | | 1 | 1 | | |
| 12 $O_2$ transfer | | | | | | | | | 1 | | | | |
| 13 $CO_2$ transfer | | | | | 1 | | | | | | | | |
| 14 $NH_3$ stripping | | 1 | | | | | | | | | | | |

| Process | S_$NH_4$ | S_$NH_3$ | S_$NO_3$ | S_$NO_2$ | S_$CO_2$ | S_$HCO_3$ | S_$CO_3$ | S_$PO_4$ | S_$O_2$ | S_H | S_OH | S_S | S_I |
|---|---|---|---|---|---|---|---|---|---|---|---|---|---|
| 15 Algal growth on $NH_4$ | -i_NALG | | | | -i_CALG | | | -i_PALG | 8i_CALG/3 + (8i_HALG - i_OALG) - 12i_NALG/7 + 40i_PALG/31 | i_NALG/14 - 2i_PALG/31 | | | |
| 16 Algal growth on $NO_3$ | | | -i_NALG | | -i_CALG | | | -i_PALG | 8i_CALG/3 + (8i_HALG - i_OALG) + 20i_NALG/7 + 40i_PALG/31 | -i_NALG/14 - 2i_PALG/31 | | | |
| 17 Algal endogenous respiration | i_NALG - f_ALG*i_NXI | | | | i_CALG - f_ALG*i_CXI | | | i_PALG - f_ALG*i_PXI | (i_OALG - f_ALG*i_OXI) - 8(i_HALG - f_ALG*i_HXI) - 8(i_CALG - f_ALG*i_CXI)/3 + 12(i_NALG - f_ALG*i_NXI)/7 - 40(i_PALG - f_ALG*i_PXI)/31 | -(i_NALG - f_ALG*i_NXI)/14 + 2(i_PALG - f_ALG*i_PXI)/31 | | | |
| 18 Algal decay | i_NALG − (1−f_ALG)i_NXS − f_ALG Y_ALG i_NXI | | | | i_CALG − (1−f_ALG)i_CXS − f_ALG Y_ALG i_CXI | | | i_PALG − (1−f_ALG)i_PXS − f_ALG Y_ALG i_PXI | | −ν_NH4/14 + (ν_NO3 + ν_NO2)/14 + 2ν_PO4/31 | | | |
| 19 Aerobic heterotroph growth on $NH_4$ | i_NSS/Y_H - i_NBM | | | | i_CSS/Y_H - i_CBM | | | i_PSS/Y_H - i_PBM | -(1-Y_H)/Y_H | -(i_NSS/Y_H - i_NBM)/14 + 2(i_PSS/Y_H - i_PBM)/31 | | -1/Y_H | |
| 20 Aerobic heterotroph growth on $NO_3$ | | | i_NSS/Y_H - i_NBM | | i_CSS/Y_H - i_CBM | | | i_PSS/Y_H - i_PBM | -(1-Y_H)/Y_H | −ν_NH4/14 + (ν_NO3 + ν_NO2)/14 + 2ν_PO4/31 | | -1/Y_H | |
| 21 Anoxic heterotroph growth on $NO_2$ | i_NSS/Y_HNO2 − i_NBM | | | -(1-Y_HNO2)/(1.71Y_HNO2) | i_CSS/Y_HNO2 - i_CBM | | | i_PSS/Y_HNO2 - i_PBM | 0 | −ν_NH4/14 + (ν_NO3 + ν_NO2)/14 + 2ν_PO4/31 | | -1/Y_HNO2 | |
| 22 Anoxic heterotroph growth on $NO_3$ | | | −(1−Y_HNO3)/(1.14Y_HNO3) + i_NSS/Y_HNO3 − i_NBM | (1−Y_HNO3)/(1.14Y_HNO3) | i_CSS/Y_HNO3 − i_CBM | | | i_PSS/Y_HNO3 - i_PBM | | −ν_NH4/14 + (ν_NO3 + ν_NO2)/14 + 2ν_PO4/31 | | -1/Y_HNO3 | |
| 23 Aerobic heterotroph endogenous respiration | i_NBM - f_XI*i_NXI | | | | i_CBM - f_XI*i_CXI | | | i_PBM - f_XI*i_PXI | -(1-f_XI) | -(i_NBM - f_XI*i_NXI)/14 + 2(i_PBM - f_XI*i_PXI)/31 | | | |

| Process | $S\_NH_4$ | $S\_NH_3$ | $S\_NO_3$ | $S\_NO_2$ | $S\_CO_2$ | $S\_HCO_3$ | $S\_CO_3$ | $S\_PO_4$ | $S\_O_2$ | S_H | S_OH | S_S | S_I |
|---|---|---|---|---|---|---|---|---|---|---|---|---|---|
| 24 Anoxic heterotroph endogenous respiration | i_NBM - f_XI*i_NXI | | (f_XI-1)/1.14 | (1-f_XI)/1.14 | i_CBM - f_XI*i_CXI | | | i_PBM - f_XI*i_PXI | | −ν_NH4/14 + (ν_NO3 + ν_NO2)/14 + 2ν_PO4/31 | | | |
| 25 Heterotroph decay | i_NBM − (1−f_XI)i_NXS − f_XI i_NXI | | | | i_CBM − (1−f_XI)i_CXS − f_XI i_CXI | | | i_PBM − (1−f_XI)i_PXS − f_XI i_PXI | | −ν_NH4/14 + (ν_NO3 + ν_NO2)/14 + 2ν_PO4/31 | | | |

In Table S7a, ν denotes the base stoichiometric coefficient in the specified state column of the same process row (blank entries are zero). The S_H coefficients for processes other than water equilibrium are on a mmol basis and their fluxes are divided by 1000 to obtain mol H+/L/d; the water equilibrium contribution is already in mol/L/d. For uptake in processes 1, 4, 15 and 16, carbon is allocated proportionally between CO2 and HCO3 according to their respective concentrations. For processes 1, 15 and the negative inorganic nitrogen uptake in process 19, TAN uptake is allocated proportionally between NH4 and NH3. The fractions are zero when the respective pool is zero. The proton flux is adjusted by the signed carbon flux shifted to HCO3 divided by 12000 and the signed nitrogen flux shifted to NH3 divided by 14000. Nitrite reduction in process 21 includes an open N2 flux.

##### Table S7b. Stoichiometric matrix: particulate and biomass state variables

| Process | X_ALG | X_S | X_I | X_H | X_AOB | X_NOB |
|---|---|---|---|---|---|---|
| 1 AOB growth | | | | | 1 | |
| 2 AOB endogenous respiration | | | f_XI | | -1 | |
| 3 AOB decay | | 1 - f_XI | f_XI | | -1 | |
| 4 NOB growth | | | | | | 1 |
| 5 NOB endogenous respiration | | | f_XI | | | -1 |
| 6 NOB decay | | 1 - f_XI | f_XI | | | -1 |
| 7 Hydrolysis | | -1 | | | | |
| 8 $CO_2/HCO_3$ equilibrium | | | | | | |
| 9 $HCO_3/CO_3$ equilibrium | | | | | | |
| 10 $NH_4/NH_3$ equilibrium | | | | | | |
| 11 Water equilibrium | | | | | | |
| 12 $O_2$ transfer | | | | | | |
| 13 $CO_2$ transfer | | | | | | |
| 14 $NH_3$ stripping | | | | | | |
| 15 Algal growth on $NH_4$ | 1 | | | | | |
| 16 Algal growth on $NO_3$ | 1 | | | | | |
| 17 Algal endogenous respiration | -1 | | f_ALG | | | |
| 18 Algal decay | -1 | 1 - f_ALG | f_ALG*Y_ALG | | | |
| 19 Aerobic heterotroph growth on $NH_4$ | | | | 1 | | |
| 20 Aerobic heterotroph growth on $NO_3$ | | | | 1 | | |
| 21 Anoxic heterotroph growth on $NO_2$ | | | | 1 | | |
| 22 Anoxic heterotroph growth on $NO_3$ | | | | 1 | | |

| Process | X_ALG | X_S | X_I | X_H | X_AOB | X_NOB |
| --- | --- | --- | --- | --- | --- | --- |
| 23 Aerobic heterotroph endogenous respiration | | | f_XI | -1 | | |
| 24 Anoxic heterotroph endogenous respiration | | | f_XI | -1 | | |
| 25 Heterotroph decay | | 1 - f_XI | f_XI | -1 | | |

#### Table S8. Parameter ranges for Morris sensitivity analysis

| Parameter | Nominal value | Lower bound | Upper bound |
| --- | --- | --- | --- |
| mu_AOB | 1.15 | 0.92 | 1.38 |
| mu_NOB | 0.35 | 0.28 | 0.42 |
| mu_ALG | 1.85 | 1.48 | 2.22 |
| mu_H | 11 | 8.8 | 13.2 |
| K_I_AOB | 150 | 120 | 180 |
| K_FA_NOB | 0.1 | 0.08 | 0.12 |
| K_FNA_NOB | 0.02 | 0.016 | 0.024 |
| K_FA_ALG | 20 | 16 | 24 |
| K_FNA_ALG | 0.05 | 0.04 | 0.06 |
| k_aO2 | 3.84 | 3.072 | 4.608 |
| k_aNH3 | 20 | 16 | 24 |
| Y_HNO2 | 0.3 | 0.24 | 0.36 |
| retention_X_NOB | 0.55 | 0.44 | 0.66 |
| retention_X_ALG | 0.76 | 0.608 | 0.912 |

The bounds represent 80–120% of each nominal input. The 30 Morris trajectories used a 20-level grid and a jump of 10 levels, yielding 450 parameter evaluations. All remaining model inputs were fixed.
